# Nothing but net: DNA barcoding of sylvatic canopy-dwelling mosquitoes uncovers high biodiversity and cryptic clades across a remote Amazonian Indigenous reserve

**DOI:** 10.64898/2026.12.15.774230

**Authors:** Evan J. Kipp, Christopher A. Shaffer, Adam Hendy, Philip Suse, Steven Suse, Matthew Marawanaru, Dhananjay Gotarkar, Kalyani Walter Sundaram, R. Elliott Oakley, Lexi E. Frank, Peter A. Larsen, Marissa S. Milstein

## Abstract

Sylvatic mosquito vectors belonging to the genera *Haemagogus* and *Sabethes* are responsible for maintaining multiple emerging arthropod-borne viruses such as yellow fever virus and Mayaro virus throughout the Neotropics and Amazon rainforest biome. Due to collection challenges and a preference for forest canopy microhabitat, these taxa are considerably understudied in comparison to other mosquito vector groups and there are limited genetic resources available for molecular identification and phylogenetic analysis. Here, we investigate the presence and genetic diversity of sylvatic *Haemagogus* and *Sabethes* mosquitoes from a remote Indigenous reserve across a highly intact forest landscape located in southern Guyana, South America. Working alongside Indigenous Waiwai parabiologists on our team, we co-developed an approach for vertically stratified sylvatic mosquito sampling that incorporated traditional Waiwai methods for constructing wooden canopy platforms and that utilized hand-nets for daytime sylvatic mosquito sampling. Over a brief sampling window, we collected 83 sylvatic mosquitoes including 41 *Haemagogus* spp. and 42 *Sabethes* spp. and compared genus-level abundance between canopy and ground levels over two study sites with disparate land-use characteristics. In addition to morphologic identification, we generated new DNA barcodes for all sylvatic mosquito specimens to characterize molecular diversity across the mitochondrial cytochrome c oxidase subunit I (COI) locus. Incorporating multiple phylogenetic and species-delimitation approaches, our findings reveal two predominant clades within *Haemagogus* and eight clades across *Sabethes*. We find genetic evidence of a putative new cryptic species of *Haemagogus* and three cryptic *Sabethes* spp. which warrant further morphologic and molecular investigation. Importantly, this work demonstrates the broad value of incorporating Indigenous knowledge and participation into neotropical mosquito research and COI barcoding efforts.

## 1 | Introduction

Given the rise in emerging and re-emerging mosquito-borne diseases over recent years, describing mosquito biodiversity and accurately identifying mosquito species are of major importance for global public health. Mosquitoes (Diptera: Culicidae) are a group with remarkable species richness with over 3,700 formally described species occupying a vast range of tropical and temperate ecosystems throughout the world (Harbach, 2025; Wilkerson et al., 2021). Yet, despite their biodiversity, a comparatively small number of mosquito species vector most mosquito-borne pathogens affecting humans. For instance, arthropod-borne viruses (arboviruses) including dengue, Zika, and chikungunya viruses are globally vectored by urban and peri-urban *Aedes aegypti* and *Ae. albopictus* mosquitoes (Kraemer et al., 2015; Lwande et al., 2020; Näslund et al., 2021). In the Neotropics, human malaria parasites (*Plasmodium* spp.) are principally spread by *Anopheles darlingi* in deforested and human-disturbed environments, with many anopheline species likely serving little or no role in transmitting *Plasmodium* to people (Bourke et al., 2018; Carlos et al., 2019; Sinka et al., 2010). Indeed, fewer than 5% of described mosquito species are the contributing vectors responsible for nearly all human mosquito-borne diseases (Harbach, 2007).

Among arboviruses maintained in sylvatic (forest) cycles involving mosquitoes and wildlife, knowledge remains limited about the species involved in transmission. Yellow fever virus (YFV), a mosquito-borne *Orthoflavivirus* (family *Flaviviriade*), illustrates this challenge. Although spillover has caused several recent epizootic outbreaks in the Americas (Rezende et al., 2018; Sacchetto et al., 2020), the virus is primarily maintained in a sylvatic cycle involving non-human primates and canopy-dwelling mosquitoes of the genera *Haemagogus* and *Sabethes* (Bonilla-Aldana et al., 2026; Vasconcelos, 2010). Though *Haemagogus* and *Sabethes* are somewhat distantly related within the Culicinae subfamily (i.e., *Haemagogus* belongs to the tribe Aedini and *Sabethes* to the tribe Sabethini), members of both genera are endemic to Central and South America and share considerable overlap in behavior and natural history (Lorenz et al., 2021). Species of *Haemagogus* and *Sabethes* are diurnally active and acrodendrophilic, exhibiting vertical dispersal in forest habitats where they preferentially seek hosts in the elevated rainforest canopies (Forattini & Gomes, 1988; Marcondes & Alencar, 2010; Pinto et al., 2009).

The genus *Haemagogus* is composed of 28 valid species, divided into two subgenera (*Haemagogus* and *Conopostegus*), while *Sabethes* contains 41 valid species over five subgenera (*Sabethes*, *Sabethoides*, *Sabethinus*, *Peytonulus*, and *Davismyia*) (Wilkerson et al., 2021). Of these, three species are incriminated as sylvatic YFV vectors: *Hg. janthinomys*, *Hg. lecuocelaenus*, and *Sa. chloropterus* (Abreu et al., 2019; Camargo-Neves et al., 2005; Stanzani et al., 2022). However, few viral surveillance studies have focused on *Haemagogus* and *Sabethes* and it is likely that other species in the genera are involved in sylvatic YFV transmission.

Additionally, these genera may also serve as vectors for other sylvatic arboviruses such as Mayaro virus (MAYV), an Oropouche-like orthobunyavirus, and other undescribed viral species (Azevedo et al., 2009; Epelboin et al., 2026; Pereira-Silva et al., 2021).

Contemporary field research into sylvatic arbovirus transmission remains constrained by challenges in accessing remote canopy habitats, along with difficulties sampling and identifying poorly studied mosquito species in these settings. Traditional methods of mosquito identification have relied on evaluating morphologic features of mosquito specimens in considerable detail, often dependent on region-specific dichotomous keys, if available (Neves et al., 2024; Wilkerson et al., 2021). Although such morphology-focused identification remains invaluable, it is highly time-consuming and necessitates considerable technical training and taxonomic expertise (Harbach, 2007). Further, it requires specimens to be in pristine condition, which is often unachievable as many mosquito collection methods (e.g., CDC-style light traps, gravid traps, aspirators) inadvertently damage scales, wings, and other crucial identifying structures (Chaiphongpachara et al., 2022; Kumar et al., 2007). These factors, combined with high mosquito biodiversity and outdated or incomplete species keys, make morphologic mosquito identification exceedingly challenging in precisely the areas of the tropics where research is needed the most (Beebe, 2018; Moraes Zenker et al., 2024).

Since its initial proposal by Hebert and colleagues (Hebert, Cywinska, et al., 2003), DNA barcoding through sequencing of the mitochondrial cytochrome c oxidase subunit I (COI) biomarker gene has become the *de facto* method for molecular species identification across invertebrates, including mosquitoes (Beebe, 2018; Gostel & Kress, 2022). When combined alongside traditional morphologic identification, an approach frequently termed ‘integrative taxonomy’ (Miralles et al., 2024), molecular identification with DNA barcoding has the added benefit of enabling identification among species complexes, cryptic species, and commonly misidentified groups (Ali et al., 2024; Chan-Chable et al., 2019; Talaga et al., 2025).

Increasingly, this approach is being applied across mosquito research efforts to inform pathogen surveillance, vector ecology, and evolutionary studies globally (Ashfaq et al., 2014; Chan-Chable et al., 2019; Kirchgatter et al., 2023; Kumar et al., 2007; Lamichhane et al., 2024; López-Rubio et al., 2016). Nevertheless, the broader utility of DNA barcoding is contingent on the completeness and accuracy of reference databases used for identifying new sequences. For mosquitoes, this is problematic as the major COI databases such as the Barcode of Life Data Systems (BOLD) and the National Center for Biotechnology Information (NCBI) Genbank currently house reference sequences for just over 30% of known mosquito species (Moraes Zenker et al., 2024). To address this, new barcoding studies are necessary, not only to characterize genetic and biogeographic species diversity, but to contribute to essential molecular resources for future research across Culicidae (Moraes Zenker et al., 2024).

Our objective in this study was to evaluate the presence and genetic diversity of sylvatic *Haemagogus* and *Sabethes* mosquitoes collected from a remote forested landscape in southern Guyana. The region of Amazonia where this work was performed is remarkable for multiple reasons. It is a large Indigenous reserve owned and managed by the Waiwai, an Indigenous horticulturalist group that practices cassava farming and subsistence hunting and fishing throughout the reserve (Milstein et al., 2024). Although the region faces a multitude of ongoing environmental threats, much of the landscape is composed of highly intact forest with minimal past human modification. As such, it represents an ideal location to study sylvatic mosquitoes. To address our objectives we: 1) performed targeted hand-net collections of *Haemagogus* and *Sabethes* mosquitoes at ground level and in the forest canopy using canopy platforms built through traditional Waiwai methods; 2) compared *Haemagogus* and *Sabethes* abundance by height and across two sampling sites in the reserve with disparate land-use characteristics; and 3) incorporated morphologic identification alongside molecular identification through DNA barcoding to investigate the diversity of *Haemagogus* and *Sabethes* and to identify cryptic lineages through a combination of phylogenetic analyses and species delimitation approaches.

## 2 | Materials and methods

### 2.1 Study site

The Kanashen Amerindian Protected Area (KAPA) is a 648,000 hectare Indigenous reserve located in far southern Guyana, South America (Figure 1). The KAPA, owned and managed by Indigenous Waiwai forager horticulturalists, is dominated by intact lowland forest and protects one of the largest tracts of contiguous rainforest in the world. The Waiwai practice the traditional subsistence strategy of swidden cassava horticulture and supplement their diets with a combination of wild meat and fish (Milstein et al., 2024). Approximately 350 Waiwai live in the KAPA, concentrated in the village of Masakeñarî. Despite recognition by community members that mosquito-borne diseases occur in the region (e.g., in gold mining areas outside of KAPA boundaries) no previous mosquito surveillance or arboviral research has been conducted in the area.

**Figure 1.**
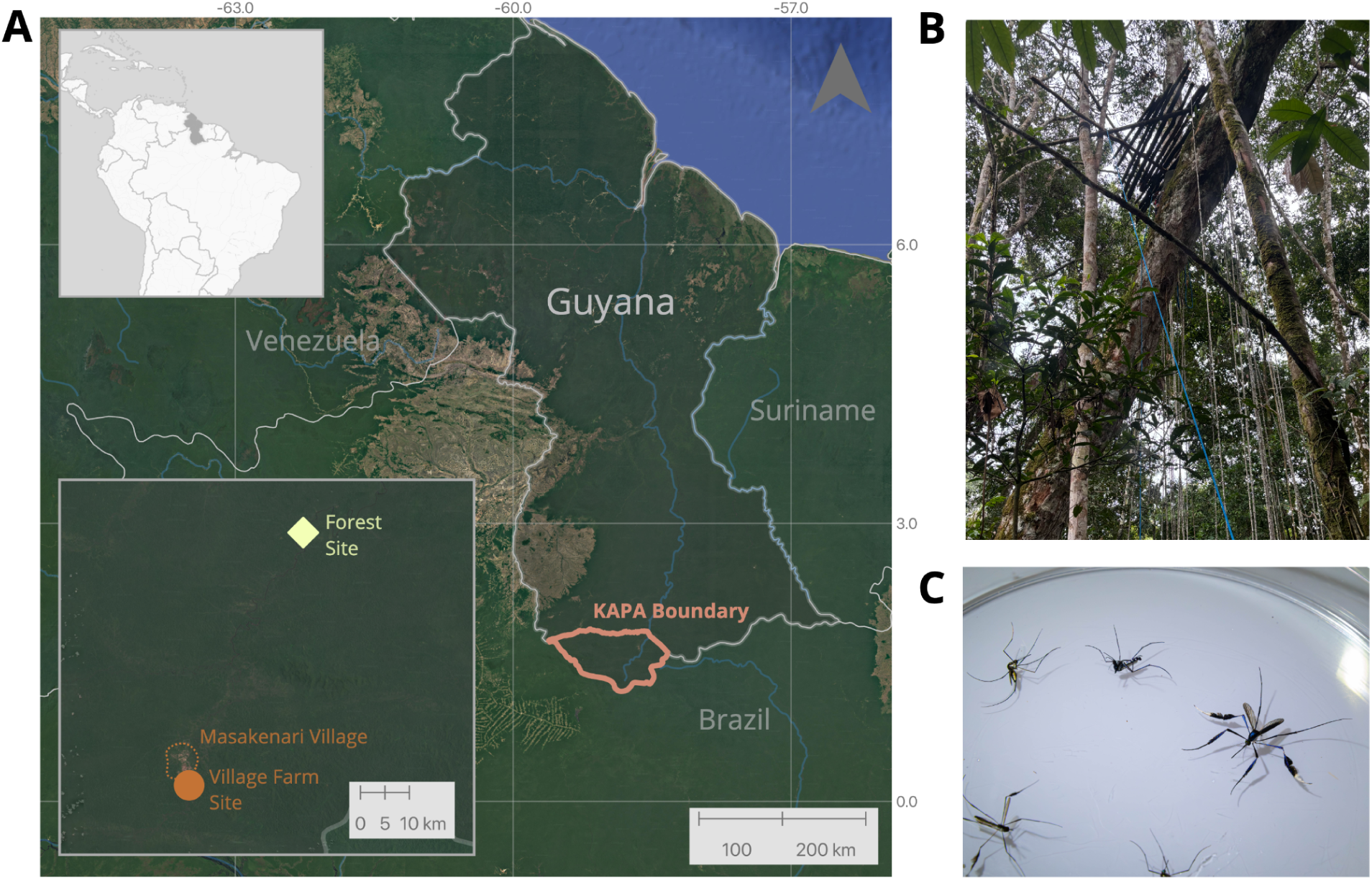
Geographic location of the Kanashen Amerindian Protected Area (KAPA) Indigenous reserve where sylvatic mosquitoes were sampled. (A) Map of the KAPA in southern Guyana with the inset in the lower left depicting locations of the forest site (yellow diamond) and village farm site (red circle) adjacent to Masakeñarî village (dashed red line). (B) Image of the 15 m platform constructed by Waiwai team members at the forest site for canopy-level mosquito collections. (C) Selection of collected *Sabethes* and *Haemagogus* mosquitoes depicting the vibrant scales present on many neotropical sylvatic species.

Field sampling was performed during an 11 day study period from July 19–30, 2024, coinciding with the wet season which lasts from mid-May through August. Two sampling sites were selected based on differing land-use characteristics (Figure 1). The first site (2°04’52.4”N 58°25’10.1”W) was located in an undisturbed, non-flooded, mixed lowland rainforest with no visible evidence of past human disturbance (hereafter referred to as the ‘forest site’). The specific location of the forest site and platform construction (see below) was chosen based on a proximity to a large treefall gap, surrounded by primary forest with a maximum canopy height of approximately 35m and 600m from the edge of the Essequibo river. The second site (1°36’56.8”N 58°37’22.3”W) was situated near a forest edge bordering Masakeñarî village and approximately 200 meters from a wide clearing containing an active, traditional Waiwai farm (hereafter referred to as the ‘village farm site’). This site consisted of non-flooded, secondary growth mixed-forest, last cleared approximately 20 years previously. The two sites were separated by approximately 56 km, with the village farm site located upriver (southwest) from the forest site.

### 2.2 Mosquito collections

Collection efforts focused on capturing diurnally active *Haemagogus* and *Sabethes* mosquitoes at ground level and in the canopy using hand-nets. We chose this method because conventional mosquito traps vary in their efficacy for capturing these species and are not designed for diurnally active mosquitoes (Hendy, et al., 2020; Hendy et al., 2021). Canopy collections were accomplished through the construction of wooden platforms built by Waiwai parabiologist team members (PS, SS, MM), using techniques and materials traditionally used by the Waiwai for hunting birds. For each platform, we used a rangefinder to identify a suitable site roughly 15 meters above the ground. All collectors wore helmets and utilized a fixed rope, harness, and jumar device to safely ascend to and descend from the platform.

We sampled mosquitoes for three days at the forest site and four days at the village farm site. Each day, collectors were stationed concurrently at ground level and on the canopy platform and approaching mosquitoes were captured using hand-nets. The number of collectors at ground level varied between one and three people, while only one collector was stationed on the platform. Sampling began at 0800 each morning and continued until approximately 1800 in the evening, depending on daily weather conditions. An hour break was taken at midday to rotate collectors on the canopy platform. Battery-powered aspirators were used to remove mosquitoes from hand-nets. Mosquitoes were then placed into 50ml conical tubes sorted by hour of collection.

Mosquitoes were anesthetized using ethyl acetate-soaked cotton balls. A stereomicroscope (AmScope) was used to perform preliminary identifications. Following multiple guides and taxonomic keys (Lane, 1953; Neves et al., 2024; Wilkerson et al., 2021), *Haemagogus* and *Sabethes* specimens were morphologically examined, identified to species rank if possible, and sorted separately from other mosquito genera. For non-target mosquitoes, morphologic identifications were performed to the genus level. Specimen voucher photos for *Haemagogus* and *Sabethes* were taken through the AmLite software interface (AmScope) using a 5 MP digital camera mounted to the stereoscope. After morphologic identification, specimens were individually preserved in DNA/RNA Shield (Zymo) and stored at −80C at the Collaborative Conservation Genomics Lab at University of Minnesota for long-term preservation.

To investigate differences in abundance of *Haemagogus* and *Sabethes* mosquitoes across the study area, hourly count data were analyzed in JMP Student Edition 19 (JMP Statistical Discovery LLC) using generalized linear models (GLM) with a Poisson distribution and a log link function. Sampling site, height, and their interaction (site x height) were included as fixed effects. Because the number of collectors varied by sampling hour, the natural log of the number of collectors was included as a log-offset term. Model fit and dispersion were evaluated using Pearson chi-square statistics (*Haemagogus*: *χ*²/DF = 0.97; *Sabethes*: *χ*²/DF = 0.99), indicating no evidence of overdispersion. Hypothesis testing was conducted using Likelihood-Ratio Chi-Square (L-R *χ*²) tests. The mosquito count data used for these Poisson GLMs are provided in the supporting information (Table S1).

### 2.3 Genomic DNA extraction

We extracted genomic DNA (gDNA) using either individual mosquito legs or whole mosquito specimens. For mosquito leg extractions, a single limb was gently separated from the specimen using a pair of forceps and placed into a Magna Lyser Green Bead tube containing 1.4 mm ceramic beads (Roche). We used the DNeasy Blood and Tissue Kit (Qiagen) for extracting gDNA from separated mosquito legs. The legs were homogenized in bead tubes in a mixture of 180 ul buffer ATL and 20 ul proteinase K, followed by an overnight incubation at 56 °C. Lysate mixtures were transferred to DNeasy spin columns, processed following the DNeasy kit protocol, and eluted into a final volume of 80 ul in elution buffer AE. For extractions from whole mosquito specimens, we extracted high molecular weight (HMW) gDNA using the Magattract HMW DNA kit (Qiagen). Whole mosquitoes were placed in 2 mL microcentrifuge tubes containing 220 ul buffer ATL and 20 ul proteinase K and crushed using a DNase/RNase-free pestle. Samples were incubated overnight on a Thermomixer 2.0 (Eppendorf) at 56 °C with 900 rpm shaking. The following day, extractions were completed using the Magattract kit tissue protocol and included the optional RNase incubation step as outlined in the kit protocol. We performed two sequential elutions using 100 ul buffer AE for a final elution volume of 200 ul.

For gDNAs extracted using both DNeasy and HMW methods, the resulting extracts were quantified on a Qubit Flex fluorometer (Invitrogen) using the 1x dsDNA high sensitivity assay. We stored all extracted gDNAs at −20 °C prior to downstream PCR experiments.

### 2.4 PCR and amplicon sequencing

We performed PCR amplification using well-established LCO1490 and HCO2198 barcoding primers (Folmer et al., 1994). This primer pair amplifies a 658 bp fragment of the invertebrate mitochondrial COI gene and has become a standard assay across many arthropod DNA barcoding efforts (Beebe, 2018; Hebert et al., 2003). PCRs were conducted using a Phusion High Fidelity PCR kit (New England Biolabs [NEB]) with a final reaction volume of 25 ul. Each PCR contained the following components: 5 ul 5x HF buffer; 0.25 ul Phusion polymerase; 1.0 ul dNTPs; 0.5 ul MgCl2; 0.5 uM of each primer oligonucleotide; 5.75 ul nuclease free water; 10 ul template DNA. As Phusion polymerase works optimally at elevated annealing temperatures in comparison to Taq, we adjusted the thermal profile for these reactions based on NEB’s Tm calculator (https://tmcalculator.neb.com/). Reactions consisted of an initial denaturation of 2 minutes at 98 °C; 40 cycles of 10 seconds at 98 °C denaturation, 30 seconds at 59 °C annealing, and 30 seconds at 72 °C extension; and a final extension of 10 minutes at 72 °C. PCR products were visualized on 1% agarose gels stained with SYBR Safe (Invitrogen).

Amplicons were enzymatically purified using ExoSAP (Applied Biosystems) and submitted to Genewiz/Azenta Life Sciences for bi-directional Sanger sequencing.

### 2.5 Phylogenetic analysis and species delimitation

Sanger sequence trace files for both forward and reverse primers for each sample were pairwise aligned using MAFFT (v7.490). Alignments were trimmed and sequence chromatograms were visually inspected to ensure agreement. Amino acid translations from extracted consensus sequences were examined within Geneious Prime (v2026.0.2) to ensure absence of internal stop codons. Sequence alignments were produced with MAFFT and phylogenetic analyses used both maximum likelihood (ML) and Bayesian inference (BI) methodologies. ML phylogenies were inferred using RAxML (v8.2.12) (Stamatakis, 2014) after first identifying the best-fit model for nucleotide substitution under Akaike information criterion with ModelTest-NG (v0.2.0) (Darriba et al., 2020). In all ML trees, we used a general time reversible nucleotide substitution model with discrete gamma model of rate heterogeneity (GTRGAMMAIX) and 2,000 rapid bootstrap iterations. BI trees were constructed with MrBayes (v3.7.2a) and included 3 million Markov chain Monte Carlo (MCMC) generations using base settings with three heated chains and one ‘cold’ chain, a 25% burn-in period, and with a sampling frequency of one per 300 trees. Trees were visualized with the iToL online tool (v7.6) (Letunic & Bork, 2024) and agreement in the topologies of ML and BI COI trees was assessed by constructing tanglegrams using SplitsTree6 (v6.7.9) (Huson & Bryant, 2024).

We also explored our COI data using multiple species delimitation models. Numerous genetic distance-based and tree-based species delimitation methods have been proposed in recent years (Miralles et al., 2024). These models cluster single-locus sequence data into molecular operational taxonomic units (MOTUs) and approximate molecular diversity to the species-level. Here, we elected to use three delimitation approaches: 1) the distance-based automatic barcode gap discovery method [ABGD] (Puillandre et al., 2012); 2) the distance-based assemble species by automatic partitioning method [ASAP] (Puillandre et al., 2021); and 3) the phylogeny-based Poisson tree processes method [PTP] (Zhang et al., 2013). The SPdel pipeline (v2.0) was used for delimitation analyses, genetic distance calculations—estimated with the Kimura 2-parameter (K2P)—and for delimitation visualizations across our COI dataset (Ramirez et al., 2023). COI consensus sequences were made publically available on NCBI Genbank (Accession numbers: QB048609–QB048691) and BOLD (boldsystems.org) sequence repositories (BOLD accession numbers pending assignment) (Ratnasingham & Hebert, 2007). We visualized the arrangement of ancestral and derived alleles by constructing haplotype networks within the software popart (v1.7) (Leigh & Bryant, 2015). Specifically, haplotype networks were inferred using the Templeton, Crandall, and Sing (TCS) statistical parsimony approach (Clement et al., 2002; Templeton et al., 1992) which is often implemented for resolving single- and multi-locus haplotype networks in delimitation studies (Duran et al., 2024; Posada-López et al., 2023; Soomro et al., 2025).

### 2.6 Ethics statement

All members of the field research team were vaccinated against YFV prior to the start of this study. To minimize the potential for mosquito bites during field sampling, collectors applied insect repellent and wore long-sleeved shirts, long pants, and closed-toed shoes during collection. Permission to perform this work was granted through the Guyana Environmental Protection Agency, Ministry of Amerindian Affairs, and Waiwai Village Council. DNA/RNA Shield preserved mosquito samples were exported following approval from the Guyana Environmental Protection Agency (Permit Number: FI/CS/16/2025) and imported to the U.S. with approval from the U.S. Department of Agriculture Animal and Plant Health Inspection Service (Permit Number: 610-24-179-91311).

## 3 | Results

### 3.1 Mosquito collections and site comparisons

Our hand-net collections included a total of 1,211 adult mosquitoes, collected over a total of seven sampling days across both sites. Of these, 83 (6.9%) belonged to the target genera of either *Haemagogus* (n= 42) or *Sabethes* (n= 41). All *Haemagogus* spp. and *Sabethes* spp. mosquitoes collected were female; no males of either genera were captured. The remaining collections were dominated by *Psorophora* spp., with *Ps. ferox* encountered in high abundance at the forest site and *Ps. cyanescens* in high abundance at the village farm site based on preliminary morphologic identifications. We also collected numerous specimens from other mosquito genera, including *Anopheles* spp., *Aedes* spp., *Culex* spp., *Limatus* spp., *Trichoprosopon* sp., and *Wyeomyia* spp. *Haemagogus* spp. and *Sabethes* spp. abundance varied significantly with both sampling site and height of collection (Table 1). The overall *Haemagogus* Poisson GLM was statistically significant (L-R *χ*² = 56.30, DF = 3, P = 0.0008) and indicated higher abundance at the forest site compared with the village farm site (L-R *χ*² = 11.31, DF = 1, P = 0.0008) and higher abundance in the canopy compared with ground level (L-R *χ*² = 51.96, DF = 1, P < 0.0001). Additionally, a significant site x height interaction was detected (L-R *χ*² = 8.46, DF = 1, P = 0.0036). The overall *Sabethes* Poisson GLM was also statistically significant (L-R *χ*² = 49.67, DF = 3, P < 0.0001). *Sabethes* abundance differed between sampling heights (L-R *χ*² = 45.59, DF = 1, P < 0.0001) but not between sites (L-R *χ*² = 2.74, DF = 3, P = 0.0978), and there was no significant site x height interaction. *Sabethes* spp. mosquitoes showed a strong preference for the canopy but were at least as likely to be found at the village farm site as they were inside the forest.

**Table 1.** Summary of mosquitoes collected by site and sampling height, standardized by sampling effort. Collector hours represent the total number of collectors summed across the hourly sampling periods to account for the presence of multiple collectors at ground height. *Haemagogus* and *Sabethes* rates in parentheses show the average number of mosquitoes sampled per collector hour.

| Site | Sampling Height | Hourly sampling periods | Collector hours | Total mosquitoes | *Haemagogus* spp. (per collector hour) | *Sabethes* spp. (per collector hour) |
|---|---|---|---|---|---|---|
| Forest | Canopy (15 m) | 22 | 22 | 48 | 20 (0.91) | 14 (0.64) |
|  | Ground (0 m) | 22 | 44 | 267 | 8 (0.18) | 2 (0.05) |
| Village Farm | Canopy (15 m) | 19 | 19 | 310 | 14 (0.74) | 20 (1.05) |
|  | Ground (0 m) | 19 | 44 | 586 | 0 (0.0) | 5 (0.11) |

### 3.2 DNA barcodes and phylogenetic analyses

We generated COI barcode sequence data for all 83 *Haemagogus* and *Sabethes* specimens collected in the study. Alignment of all 658 bp COI sequences from the 42 *Haemagogus* samples revealed 608 conserved sites, 50 polymorphic sites, 11 singleton sites, and 39 parsimony informative sites. The COI alignment from the 41 *Sabethes* samples contained fewer conserved sites at 454, 204 polymorphic sites, 25 singleton sites, and 179 parsimony informative sites. Our phylogenetic analyses revealed two major clades within the *Haemagogus* specimens. The phylogenetic trees constructed using BI and ML methods were largely in topological agreement, with minor differences noted in the placement of reference sequences for taxa not found in our KAPA sample (e.g., *Hg. leucocelaenus* and *Hg. capricornii*) (Figure S1). Generally, support values were greater across trees inferred through BI. Of the 42 *Haemagogus* samples, 19 clustered within a well supported monophyletic clade alongside *Hg. janthinomys* references originating from throughout Amazonia and Trinidad (Figure 2). The other 23 *Haemagogus* sequences clustered together within a monophyletic clade with high support and for which we could find no close species relative in the public sequence databases (Figure 2). We refer to this putative new species as *Hg.* sp. KAPA. Interestingly, this putative cryptic species was predominantly collected within the forest site (n=21) in comparison to the village farm site (n=2), whereas samples that clustered with *Hg. janthinomys* were found in greater abundance at the village farm site (n=12) in comparison to the forest site (n=7).

**Figure 2.**
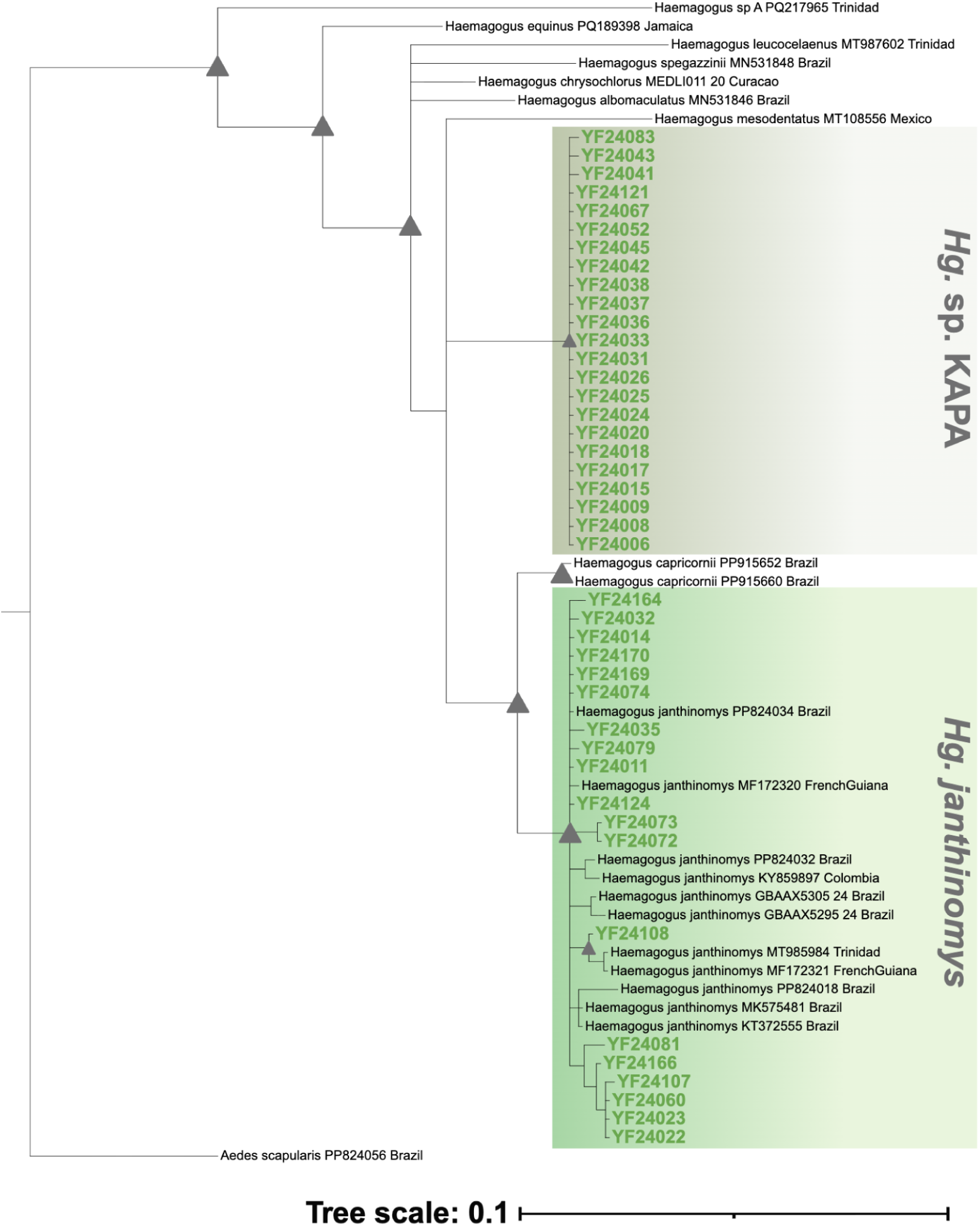
Phylogenetic tree inferred through Bayesian inference using *Haemagogus* COI gene sequences. Sequences generated in this study are labeled with ‘YF’ prefixes and are in bold green font. Major clades containing newly generated sequences from the KAPA study site are highlighted within colored blocks. Gray triangles represent relevant nodes with posterior probability values of 85% and above.

The phylogenetic trees built for our 41 *Sabethes* COI sequences revealed greater genetic and taxonomic diversity, with both BI and ML trees in full agreement in topology (Figure S2). We identified eight clades within the *Sabethes* COI dataset, including three potential cryptic species. *Sabethes (Sabethoides) glaucodaemon* (n= 14) and *Sa. (Sabethes) belisarioi* (n= 12) were the most abundant *Sabethes* taxa detected (Figure 3). We additionally detected *Sa. (Sab.) chloropterus* (n= 5), *Sa. (Sa.) cyaneus* (n= 4), and *Sa. (Sa.) quasicyaneus* (n= 3), and identified sequences from three specimens that may represent cryptic species: *Sa*. sp. KAPA-01; *Sa*. sp. KAPA-02; *Sa*. sp. KAPA-03 (Figure 3). For these putative cryptic species, a significant genetic distance separated each from the closest reference COI sequence. *Sa*. sp. KAPA-01 clustered most closely with a *Sa. conditus* reference from Brazil, separated by a 6.2% K2P distance. A 6.7% distance separated *Sa*. sp. KAPA-02 from its nearest neighbor, an unidentified *Sabethes* sp. COI sequence from Peru. And separated by a 9.4% K2P distance, *Sa*. sp. KAPA-03 clustered closest to a *Sa. tarsopus* reference from Brazil (Figure 3).

**Figure 3.**
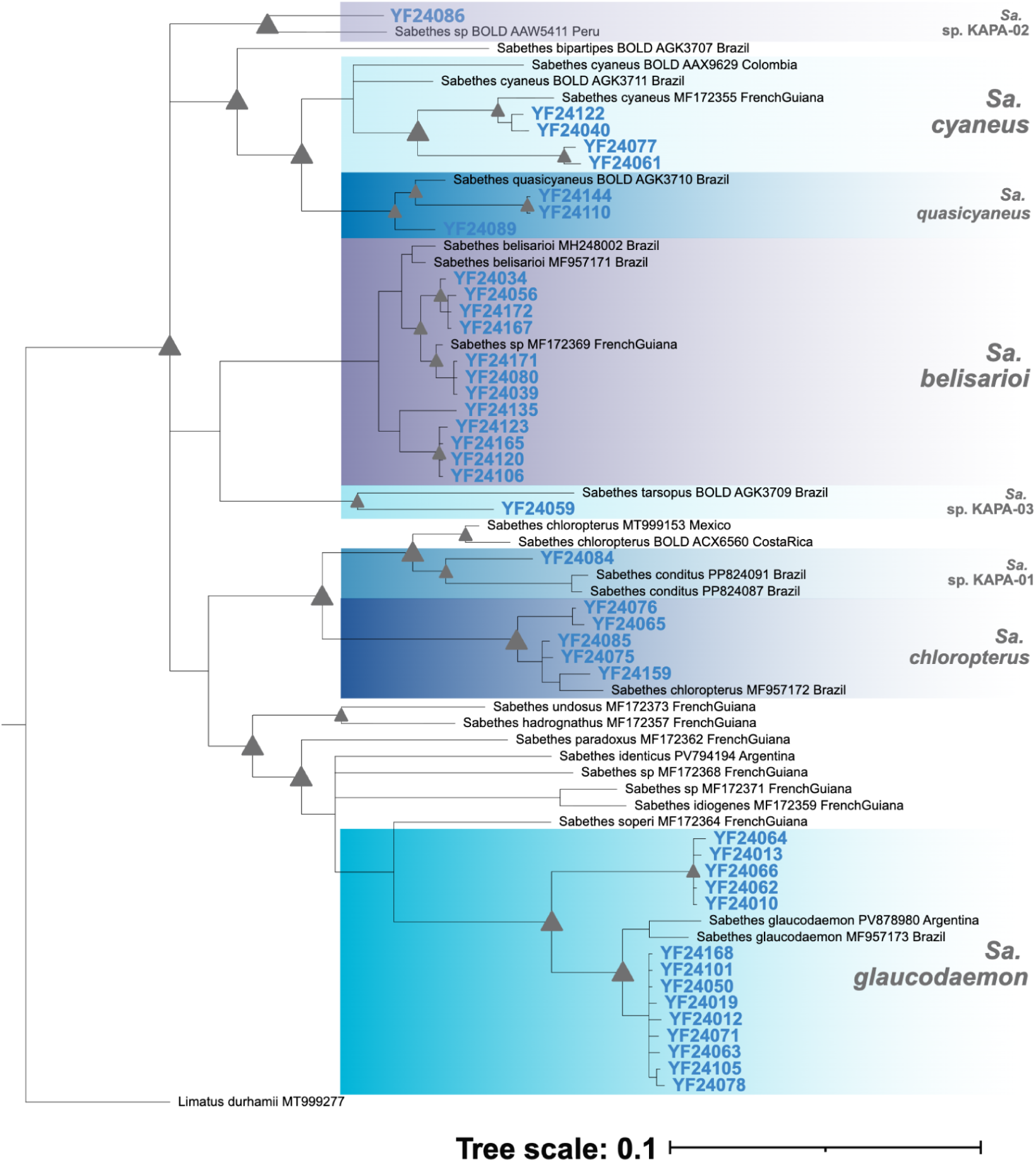
Phylogenetic tree inferred through Bayesian inference using *Sabethes* COI gene sequences. Sequences generated in this study are labeled with ‘YF’ prefixes and are in bold blue font. Major clades containing newly generated sequences from the KAPA study site are highlighted within colored blocks. Gray triangles represent relevant nodes with posterior probability values of 85% and above.

### 3.3 COI sequence divergence and species delimitation

Mean intraspecific genetic distances were lower across *Haemagogus* samples and greater among *Sabethes*. For the two *Haemagogus* taxa, the average intra-group K2P distance for *Hg. janthinomys* samples was 0.66%, whereas those clustering with *Hg.* sp. KAPA shared greater genetic similarity and an average K2P distance of 0.04% (Table 2). An estimated 5% interspecific genetic distance was found to separate *Hg. janthinomys* and *Hg.* sp. KAPA (Table 2; Figure S3). Average intraspecific distances across the *Sabethes* samples was notably higher, ranging from 1.96%–4.74%. Mean intraspecific K2P distance was highest for *Sa. cyaneus* (4.74%) and also above 3% for both *Sa. quasicyaneus* and *Sa. glaucodaemon*. Conversely, within-group K2P distances were lower for *Sa. belisarioi* and *Sa. chloropterus* at roughly 2% (Table 2). In comparison to *Haemagogus*, interspecific K2P distances to nearest neighboring taxa were higher across all *Sabethes*, ranging from 8.72% (*Sa. cyaneus*–*Sa. quasicyaneus* pairing) to an over 11% distance between *Sa. glaucodaemon* and its nearest neighbor *Sa. belisarioi* (Table 2; Figure S4).

**Table 2.** Summary of the mean and maximum intra-group genetic distances based on the Kimura 2-parameter (K2P) for observed *Haemagogus* and *Sabethes* species groups. Nearest neighbor estimations presented are inferred from COI data generated in this study and do not include public reference sequences.

|  | Number of specimens | Mean intra-group K2P distance (%) | Maximum intra-group K2P distance (%) | K2P distance to nearest neighbor (%) (Nearest neighbor taxa) |
|---|---|---|---|---|
| *Haemagogus* (n=42) |  |  |  |  |
| *Hg. janthinomys* | 19 | 0.66 | 1.39 | 5.03 (*Hg. sp.* KAPA) |
| *Hg.* sp. KAPA | 23 | 0.04 | 0.30 | 5.03 (*Hg. janthinomys*) |
| *Sabethes* (n=41) |  |  |  |  |
| *Sa. glaucodaemon* | 14 | 3.10 | 6.52 | 11.12 (*Sa. belisarioi*) |
| *Sa. chloropterus* | 5 | 2.34 | 4.10 | 9.40 (*Sa.* sp. KAPA-01) |
| *Sa. quasicyaneus* | 3 | 3.18 | 4.77 | 8.72 (*Sa. cyaneus*) |
| *Sa. cyaneus* | 4 | 4.74 | 6.9 | 8.72 (*Sa. quasicyaneus*) |
| *Sa. belisarioi* | 12 | 1.96 | 3.27 | 10.07 (*Sa.* sp. KAPA-02) |
| *Sa.* sp. KAPA-01 | 1 | N/A | N/A | 9.40 (*Sa. chloropterus*) |
| *Sa.* sp. KAPA-02 | 1 | N/A | N/A | 10.07 (*Sa. belisarioi*) |
| *Sa.* sp. KAPA-03 | 1 | N/A | N/A | 10.24 (*Sa. belisarioi*) |

To further characterize molecular diversity found throughout our COI dataset, we performed haplotype analyses by constructing TCS haplotype networks and through three species delimitation methods: ABGD, ASAP, and PTP. All these methods largely recapitulated our phylogenetic and morphologic findings while also revealing additional potential cryptic diversity. For *Haemagogus*, TCS network analysis revealed two major groups, with most individuals in the *Hg.* sp. KAPA group sharing a single haplotype, while an assortment of discrete but related haplotypes were uncovered across the *Hg. janthinomys* samples (Figure 4). The same TCS analysis applied across our *Sabethes* sequences revealed a much greater diversity and arrangement of haplotype groups (Figure 4). As expected, the overall higher intra-group and inter-group genetic diversity in our *Sabethes* sequences yielded a greater number of missing intermediate haplotypes within the network and more distance between haplotypes within *Sabethes* clades (Figure 4).

**Figure 4.**
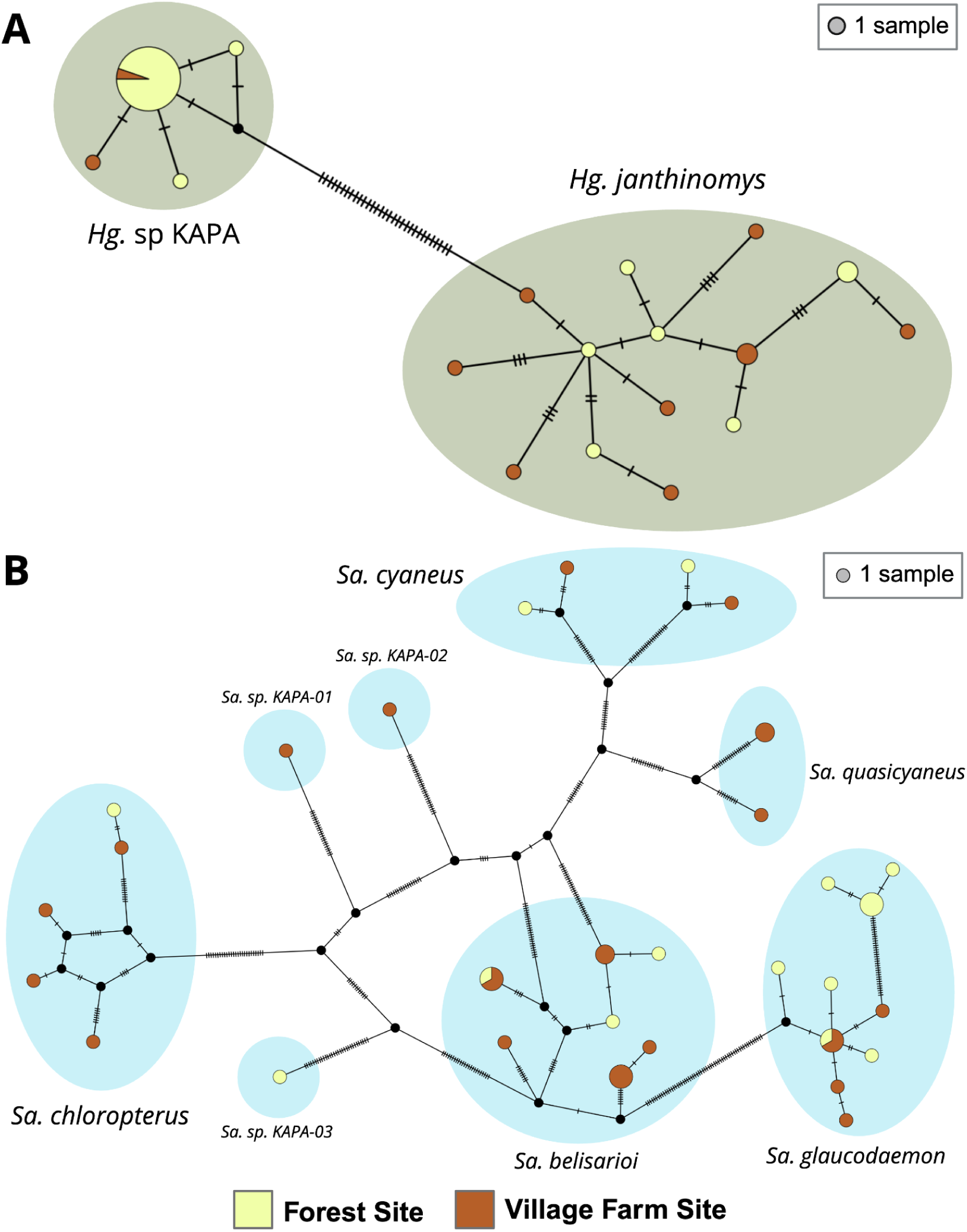
Haplotype networks built with COI sequence alignments showing major haplotype group sampled across both target mosquito genera. (A) TCS network map for *Haemagogus* COI sequences depicting two major haplotype groups resolved. (B) TCS network map for *Sabethes* COI sequences that show greater genetic diversity across the dataset and the clustering of samples into eight major groups. Haplotypes are shown as circles and are colored by sampling location within the KAPA. Circle sizes are proportional to the number of individuals sharing a particular haplotype. Mutational steps between haplotypes are presented as tick marks along each line and black circles are representative of unsampled intermediate haplotypes.

Across our *Haemagogus* COI dataset, the results from the species delimitation analyses were in agreement with our phylogenetic findings. All three delimitation approaches—ABGD, ASAP, PTP— produced the same two MOTU groups to separate *Hg. janthinomys* and *Hg.* sp. KAPA sequences (Figure 5). Species delimitation results across *Sabethes* sequences varied by delimitation approach and in all cases approximated higher MOTU diversity than was uncovered by phylogenetic/morphologic assessment. Both ABGD and PTP yielded 12 separate MOTUs and ASAP yielded 11 MOTUs. Consensus MOTUs estimated across all three methods upheld *Sa. belisarioi*, *Sa. chloropterus*, *Sa*. sp. KAPA-01, *Sa*. sp. KAPA-02, and *Sa*. sp. KAPA-03 as separate MOTUs, whereas *Sa. glaucodaemon*, *Sa. cyaneus*, and *Sa. quasicyaneus* were each split into two consensus MOTUs (Figure 5). Together, the findings across all haplotype and delimitation analyses readily separate our *Haemagogus* COI sequences into two species groups, in agreement with our phylogenetic analyses. For the *Sabethes* COI sequences in which there is considerably greater interspecific and intraspecific genetic diversity, our phylogenetic results may be underestimating taxonomic diversity, as both haplotype and species delimitation analyses suggest the presence of multiple additional cryptic groups in the *Sabethes* sample.

**Figure 5.**
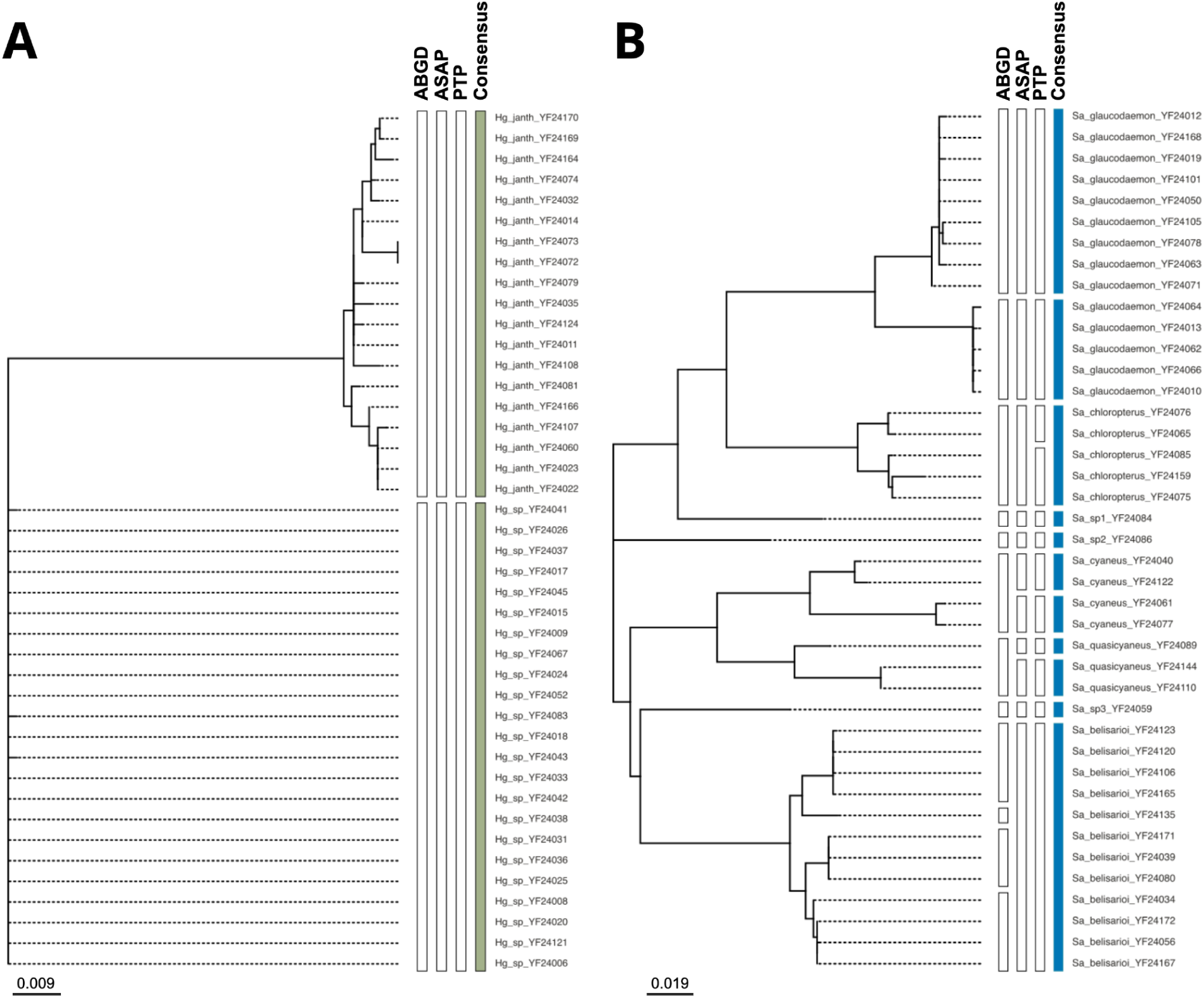
Species delimitation estimates plotted against a maximum likelihood phylogeny for *Haemagogus* (A) and *Sabethes* (B) sequences generated in this study. Delimitation methods are abbreviated as ABGD (Automatic Barcode Gap Discovery), ASAP (Assemble Species by Automatic Partitioning), and PTP (Poisson Tree Processes). The consensus delimitation estimated across all three delimitation methods is shown in green (*Haemagogus*) and blue (*Sabethes*).

## 4 | Discussion

Our study evaluated the presence and genetic diversity of sylvatic *Haemagogus* and *Sabethes* mosquitoes collected from an intact forest landscape in southern Guyana, South America. To our knowledge, this research represents the first study of sylvatic YFV mosquitoes in southern Guyana. We used hand-nets to specifically target sylvatic *Haemagogus* and *Sabethes* mosquitoes at ground level and on 15m platforms constructed in the forest canopy at an intact forest site and a village farm site. We found significant stratification across both sites, where *Haemagogus* spp. and *Sabethes* spp. were more abundant in the canopy than on the forest floor. These findings are consistent with previous studies on activity patterns and vertical dispersal in these taxa (Hendy et al., 2020; Pinto et al., 2009; Trapido & Galindo, 1957). Among *Haemagogus* spp., we found a significant interaction effect with site and vertical stratification, where *Haemagogus* spp. were more abundant in the canopy at the forest site. We did not see this interaction effect with *Sabethes* spp. Although abundance differed between heights, where across both sites *Sabethes* spp. were significantly more abundant in the canopy than at ground level, we found no significant difference in abundance across the two sites. Collectively, these findings are consistent with previous research which suggest that *Haemagogus*, and the sylvatic vector *Hg. janithnomys* in particular, are heavily associated with forested settings (Alencar et al., 2005, 2016), whereas *Sabethes* spp. are more likely to inhabit a broader range of environments including rural and peri-urban areas (Almeida et al., 2023; Hendy et al., 2024). Although *Sabethes* is considered to be a secondary vector for YFV (Abreu et al., 2019; Camargo-Neves et al., 2005; Stanzani et al., 2022), given its broader range, it may play a more primary role in serving as a bridge vector for spillover and spillback of YFV in this region.

Two clades within the genus *Haemagogus* were identified through phylogenetic and species delimitation analyses: *Hg. janthinomys* and *Hg.* sp. KAPA, a putative novel species. *Hg.* sp. KAPA is separated from its nearest neighbors (i.e., *Hg. janthinomys* and *Hg. capricornii*) by an interspecific K2P genetic distance of more than 5%, considerably greater than the ∼3% distance threshold frequently used for delineating animal species with the COI mitochondrial marker (Hebert et al., 2003; Hebert et al., 2003). With morphological identification alone, we were unable to differentiate between these clades, as all female mosquito specimens collected in the KAPA shared morphologic features consistent with *Hg. janthinomys*. The presence of species complexes within *Haemagogus* has been previously established and, in particular, *Hg. janthinomys* form a complex with the species *Hg. capricornii* (Arnell, 1973). While *Hg. janthinomys* is a habitat generalist with a wide distribution over South and Central America and Trinidad, *Hg. capricornii* has a range that is largely restricted to the Atlantic Forest of southern Brazil (Forattini & Gomes, 1988). Female and immature specimens of these species are effectively indistinguishable via morphology which has led to considerable taxonomic debate and the ongoing incorporation of molecular methods for their differentiation (Abreu et al., 2026; Arnell, 1973; Silva et al., 2019; Telles-de-Deus et al., 2024). Our findings here suggest that *Hg.* sp. KAPA is genetically distinct from both *Hg. janthinomys* and *Hg. capricornii* despite overlapping morphology. As *Hg. janthinomys* is considered a primary enzootic vector of YFV and has been linked to multiple human outbreaks throughout South America (Abreu et al., 2019), additional work to characterize *Hg.* sp. KAPA is essential to further understand its natural history, morphology, taxonomic placement, and potential role as a sylvatic arbovirus vector.

In comparison to *Haemagogus*, our *Sabethes* collections yielded considerably greater taxonomic diversity. We identified at least eight species-level clades, including three putative new species, however our species delimitation findings suggest the presence of additional cryptic variation among our *Sabethes* COI dataset. *Sabethes glaucodaemon* and *Sa. Belisarioi* represented the most abundant *Sabethes* spp. found, and both have been reported previously from Guyana (Wilkerson et al., 2021). Despite ranging widely throughout South America, few surveillance studies have focused on these species and consequently, their role as arboviral vectors is unestablished. Both are known to descend from the canopy and feed on humans, and *Sa. glaucodaemon* is considered a potential sylvatic YFV vector, while *Sa. belisarioi* has not been implicated in YFV transmission but has been found naturally infected with Saint Louis encephalitis virus (Neves et al., 2024). Interestingly within our *Sa. glaucodaemon* specimens, we identified two well-supported clades that were upheld as distinct MOTUs by all three delimitation approaches. This suggests that, despite morphologic similarity to *Sa. glaucodaemon*, some specimens may in fact be part of a new cryptic species warranting further investigation.

Likewise, we noted the additional presence of three putative cryptic *Sabethes* spp. based on COI sequences from single specimens. For each of these, a minimum 6% interspecific K2P distance separated each from their closest phylogenetic relative. We also collected a small number of *Sa. chloropterus* (n= 5), a species that has also been previously reported from Guyana and that is considered an important YFV vector (De Oliveira et al., 2023; Stanzani et al., 2022; Wilkerson et al., 2021). Interestingly, despite the limited sample size, 80% of *Sa. chloropterus* specimens were collected from the village farm site, a finding that is consistent with previous research suggesting that this species is somewhat adaptable to human-modified landscapes and rural edges (Hendy et al., 2024). Although preliminary, these results support the need for future investigations on the role of *Sa. chloropterus* as an important bridge vector for YFV. Lastly, we report the collection of *Sa. quasicyaneus*, a species with unestablished vector potential and collection records in Brazil, Colombia, French Guiana, and Peru, but which has not been previously reported in Guyana (Wilkerson et al., 2021).

We situate this work as a pilot study with important limitations worth highlighting for future research. Importantly, this study was conducted over a limited field sampling window. While we aimed to maximize mosquito collections, sampling effort was not fully equivalent between ground and canopy levels at each site. While canopy platforms were constructed to accommodate a single collector, we often stationed 2–3 collectors at ground level. This was done to increase collection numbers and provide training to Waiwai parabiologists for future longitudinal mosquito sampling. Although the presence of multiple collectors was factored into our GLMs and collection comparisons between site and height, we note that the number of collectors does not necessarily scale linearly with sampling effort or success (i.e., having two collectors on the ground does not mean that twice as many mosquitoes are attracted or captured). Further, the limited collection time frame we had at each site precluded us from performing morphologic identifications on non-target mosquito taxa. Further, we did not collect sufficient numbers of sylvatic mosquitoes to investigate species-specific differences between height and sampling site, instead choosing to focus comparisons at the genus level. While this approach uncovered noteworthy differences between *Haemagogus* spp. and *Sabethes* spp. abundance broadly, we were unable to make comparisons among sylvatic species which undoubtedly exhibit species-level variation in habitat preference, behavior, and vectorial capacity.

For this work, we chose to focus molecular analyses on the mitochondrial COI locus due to the wide availability of reference sequences for many *Haemagogus* spp. and *Sabethes* spp. for making sequence-based comparisons. However, lack of mosquito species representation in barcoding databases (e.g., BOLD and Genbank) is a recognized limitation affecting mosquito barcoding studies (Moraes Zenker et al., 2024). While both *Haemagogus* and *Sabethes* are better represented than some mosquito genera, a full 50% of valid *Haemagogus* spp. and 54% of *Sabethes* spp. do not have a COI sequence published to a public repository to date (*BOLDv5:*

*The Barcode of Life Data Systems Version 5*, 2026; Accessed 27 October 2026). The COI data generated here are nevertheless a valuable resource for future genetic study of *Haemagogus* and *Sabethes* and we hope additional research will continue to increase species representation for these important vectors across mosquito barcoding databases. A recent study by Abreu and colleagues brought into question the utility of the COI locus for differentiating *Hg. janthinomys* from *Hg. capricornii*, demonstrating mito-nuclear discordance as a potential result of mitochondrial introgression or recent hybridization between these closely related species in areas of the Brazilian Atlantic Forest where they are sympatric (Abreu et al., 2026). While the higher inter-specific genetic distances observed between *Hg. janthinomys* and *Hg.* sp. KAPA in our study are suggestive of a more ancient speciation event, we recognize that sequencing of the COI locus alone is not always sufficient for resolving complex evolutionary histories and for molecular identification among recently speciated mosquito clades. In future work, we plan to incorporate sequence data from additional mitochondrial and/or nuclear loci to better characterize fine-scale phylogenetic/phylogenomic patterns within these sylvatic species.

The findings in this study offer a snapshot into sylvatic *Haemagogus* and *Sabethes* biodiversity across a region of Amazonia where minimal to no mosquito research has been previously performed. We demonstrate that hand-net collection of individual mosquitoes, although time intensive, is a low-tech yet highly efficacious approach for diurnal sylvatic mosquito collections, particularly in highly remote sites like the KAPA. Additionally, pairing morphological and molecular identification allowed us to identify a potentially new species, *Hg.* sp. KAPA, as well as infer the presence of additional cryptic variation among our *Sabethes* COI dataset. Importantly, Indigenous reserves like the KAPA, where Indigenous peoples own and manage large tracts of intact forests, represent key areas where scientific researchers can collaborate with local Indigenous communities to better understand sylvatic vector and arbovirus ecology.

## Supporting information

S1 Table: Mosquito count data

S2 Table: Mosquito metadata

## Acknowledgements

We are deeply grateful to the Waiwai Village Council, Toshao Joseph Ayaw, and the community of Masakeñarî for permission to conduct this research and for their support of ongoing research in the KAPA. We are thankful to the Guyana Environmental Protection Agency, Protected Areas Commission, and Ministry of Amerindian Affairs for permitting this research. We are also grateful to Dr. Gyanpriya Maharaj at the University of Guyana for assistance with sample housing and export, and to Dr. Lynn Waterhouse at the Minnesota Cooperative Fish and Wildlife Research Unit for laboratory facility support. Manuscript figures were produced partially using Biorender software (biorender.com).

## Data Availability Statement

All the required data are uploaded as supplementary material. Consensus COI barcode sequences generated in this study are publicly available through NCBI Genbank under accession numbers QB048609–QB048691. All additional data including specimen metadata and mosquito count data used for site and height abundance comparisons are presented in the supporting information.

