## Supporting Information: Figures S1 - S4 for "Nothing but net: DNA barcoding of sylvatic canopy-dwelling mosquitoes uncovers high biodiversity and cryptic clades across a remote Amazonian Indigenous reserve"




| | | |
| --- | --- | --- |
| Figure S1. | Tanglegram co-phylogeny for *Haemagogus* | Page 2 |
| Figure S2. | Tanglegram co-phylogeny for *Sabethes* | Page 3 |
| Figure S3. | Genetic distance heatmap and barcode gap for *Haemagogus* | Page 4 |
| Figure S4. | Genetic distance heatmap and barcode gap for *Sabethes* | Page 5 |

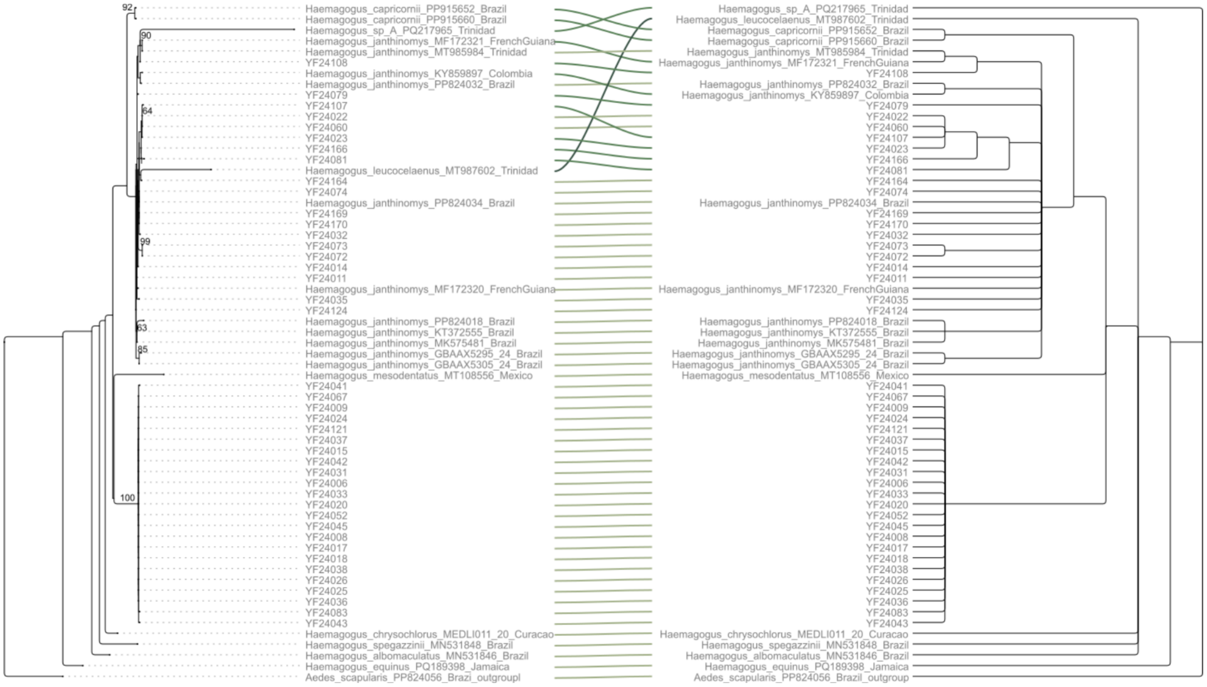


Figure S1: Tanglegram depicting a co-phylogeny for *Haemagogus* constructed from maximum likelihood (left) and Bayesian inference (right) trees. Between trees, taxa are linked with green lines to illustrate topological agreement between both phylogenetic methods.

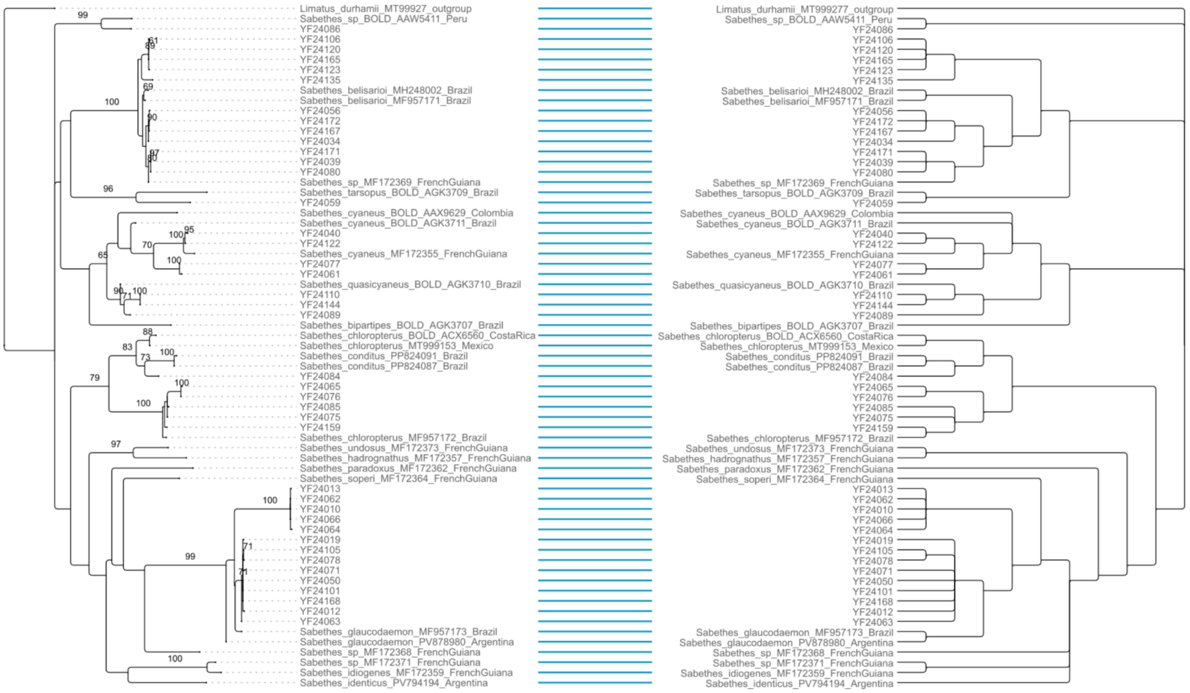


Figure S2: Tanglegram depicting a co-phylogeny for *Sabethes* constructed from maximum likelihood (left) and Bayesian inference (right) trees. Between trees, taxa are linked with blue lines to illustrate topological agreement between both phylogenetic methods.

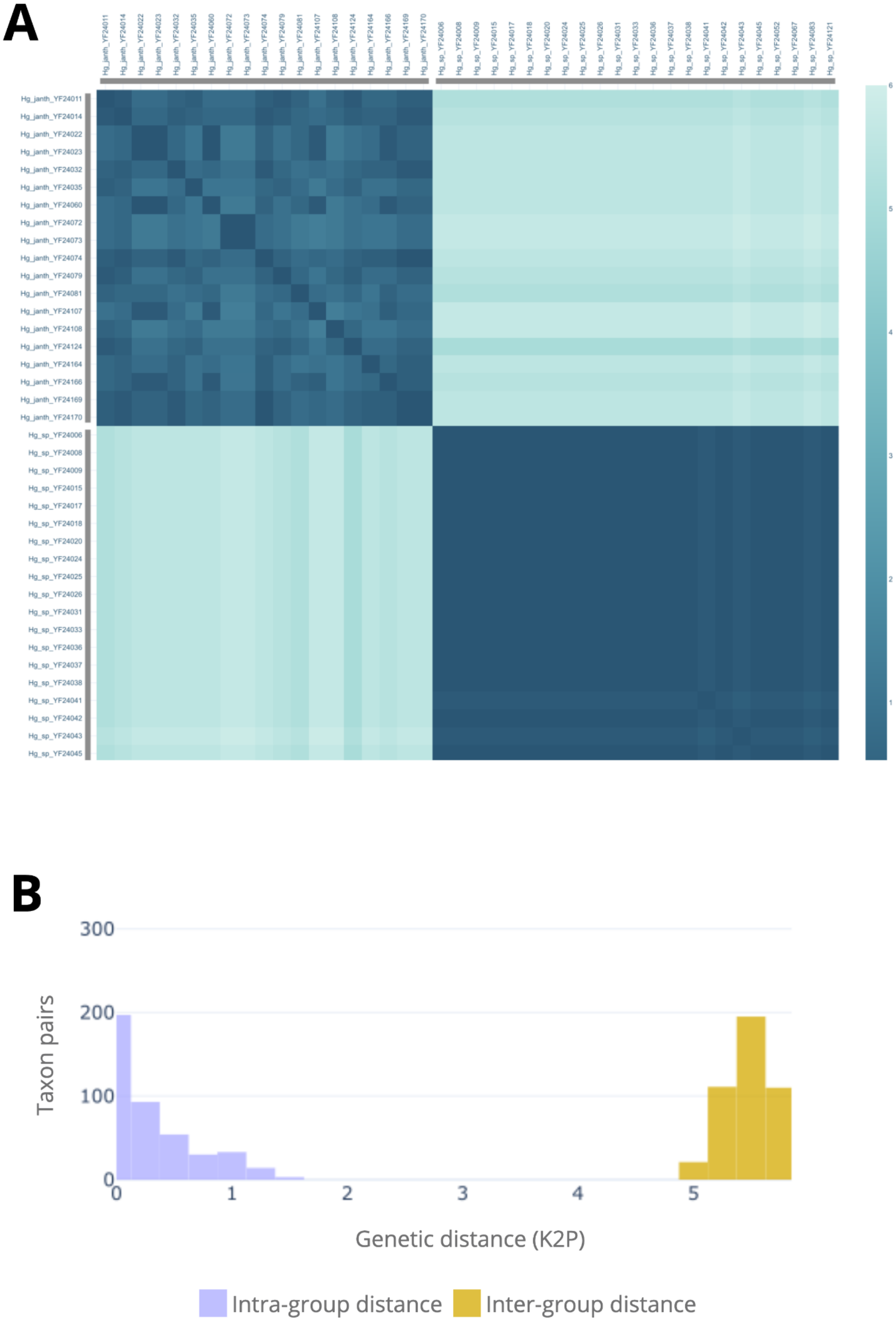


Figure S3: Pairwise genetic distances calculated using the Kimura 2-parameter (K2P) across *Haemagogus* COI sequences. (A) Heatmap of K2P distance matrix ranging from 0% (dark blue) to 6% and above (light blue). (B) Bar plot depicting the 'DNA barcode gap' between pairwise intra-group and inter-group genetic distances across all *Haemagogus* COI sequences.

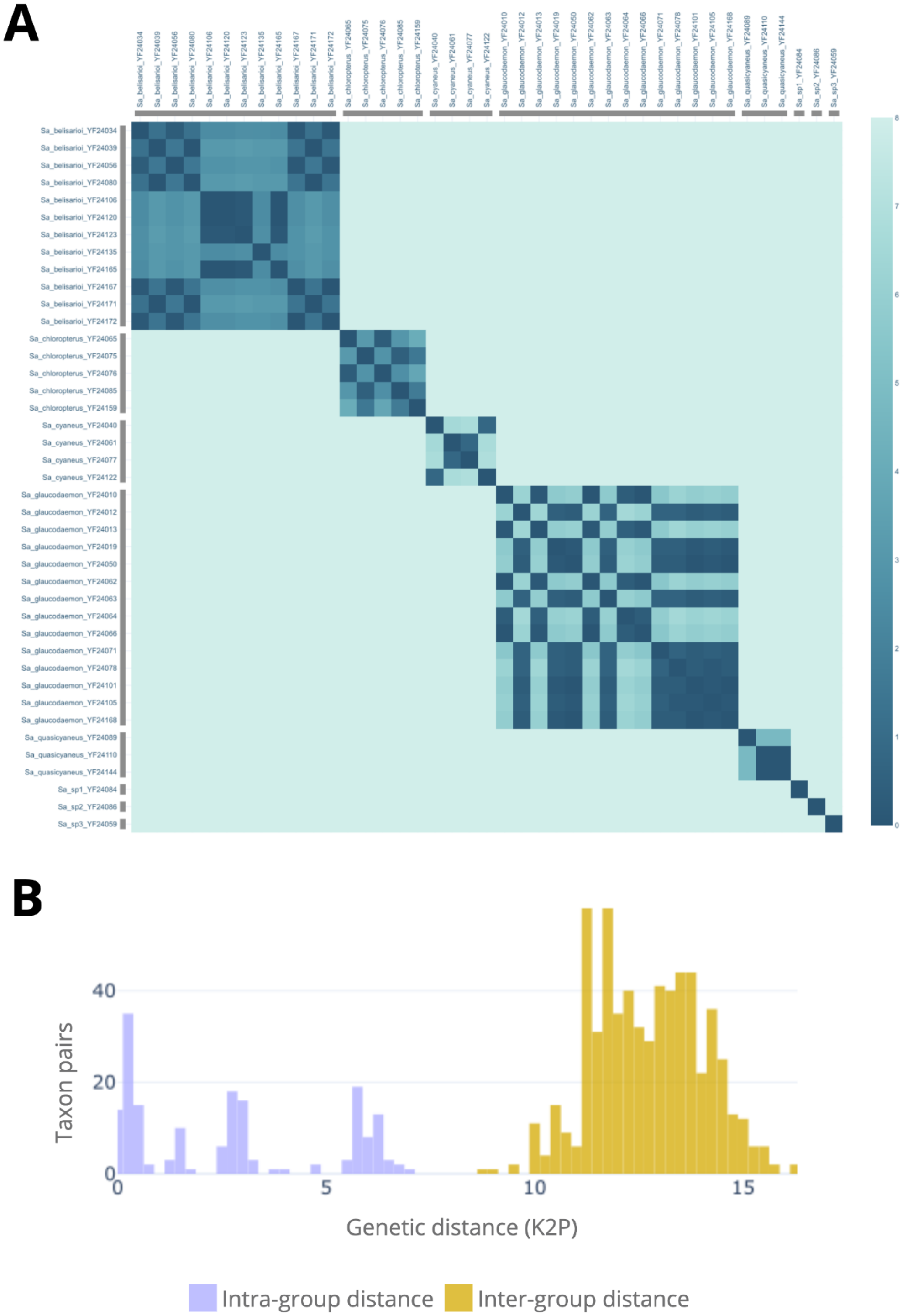


Figure S4: Pairwise genetic distances calculated using the Kimura 2-parameter (K2P) across *Sabethes* COI sequences. (A) Heatmap of K2P distance matrix ranging from 0% (dark blue) to 8% and above (light blue). (B) Bar plot depicting the 'DNA barcode gap' between pairwise intra-group and inter-group genetic distances across all *Sabethes* COI sequences.
